# Nucleoid-associated proteins in bacteriophages

**DOI:** 10.64898/2026.12.17.774145

**Authors:** Pauline Misson, Tobias Warnecke

## Abstract

In the evolutionary arms race between phages and their bacterial hosts, chromatin is a recurrent battleground. To counteract chromatin-based silencing, facilitate integration into the host genome, or subvert the host’s ability to launch appropriate transcriptional responses, phages have evolved to manipulate the nucleoid-associated proteins (NAPs) that govern bacterial genome accessibility and regulation. In a few documented instances, this manipulation toolkit includes NAPs themselves, acquired by the phage and co-opted for its own ends. Whether NAPs are regular constituents of phage genomes, however, and how they are typically deployed to benefit phage fitness remains unknown. Here, we survey more than 150,000 phage genomes to find homologs of three bacterial NAPs - Lsr2, Hc1, and HU – to be common parts of phage coding repertoires. Phage NAP homologs often diverge significantly from their closest bacterial counterparts. For Lsr2 and HU, sequence diversity is conspicuously elevated in protein regions important for DNA binding or oligomerization, suggestive of adaptive divergence. Phage NAP homologs often co-segregate with other chromatin-associated proteins, suggesting deployment as part of an integrated programme to manipulate host chromatin or chromatinize the phage’s own DNA. Finally, phages that encode NAP homologs tend to have longer genomes and a higher AT content compared to controls suggesting that the acquisition of NAPs can affect phage genome evolution. Overall, our results indicate that NAPs are an important feature of phage biology, extending well beyond the scattered examples known to date.

## INTRODUCTION

Bacteria encode sets of abundant, basic proteins that affect all DNA-templated processes, including transcription, replication, and DNA repair (Dillon and Dorman 2010). Collectively, these nucleoid-associated proteins (NAPs) govern the structure and accessibility of the nucleoid. This matters not only for the timely execution of gene-regulatory programs but is also important in the defence against selfish elements that seek access to (and/or control over) the host genome. Notably, chromatin represents a barrier that temperate phages, and retroviruses in eukaryotes, need to overcome to integrate into the host genome (Jong et al. 2014; Kvaratskhelia et al. 2014; Choe et al. 2022). Even if integration is successful, chromatinization of prophage DNA can protect the host by preventing expression and future mobilization. Indeed, several NAPs, including H-NS in Gammaproteobacteria and Lsr2 in Actinomycetota, have evolved into specialized silencers that bind xenogenic DNA and generate domains of restricted transcriptional activity (Pfeifer et al. 2019; Singh et al. 2015). To successfully execute their life cycle, temperate phages therefore need to negotiate chromatin as both an entry and an exit barrier, while virulent and temperate phages alike need to prevent host NAPs from interfering with their replication program. In addition, phages of any flavour stand to gain from meddling with bacterial NAPs in as far as this might cripple the host’s ability to launch adaptive transcriptional responses.

It is not surprising, then, that phages have evolved a variety of molecular tools and strategies to tamper with the NAPs of their host. The 5.5 protein of T7 phage, for example, interacts with *E. coli* H-NS to prevent H-NS oligomerization, which is required for silencing (Liu and Richardson 1993). Similarly, the gp4 protein of Pseudomonas phage LUZ24 interferes with DNA-binding of MvaT, a xenogenic silencer encoded by its host *Pseudomonas aeruginosa* (Wagemans et al. 2015).

In several instances, interactions with host NAPs have evolved beyond tactical countermeasures to the point where successful integration, replication, assembly, packaging, or excision have become dependent on NAPs encoded by the host (Dulberger et al. 2023; Ball and Johnson 1991; Xin and Feiss 1993). Phage lambda, for example, is reliant on *E. coli*’s IHF (integration host factor) proteins for integration (Miller and Friedman 1980). Given the close links between phages and the NAPs of their bacterial hosts, one might suspect that phages exist that encode their own NAPs, perhaps originally poached from their host but evolved to benefit phage fitness (Pfeifer et al. 2019; Flores-Ríos et al. 2019; Chakraborti et al. 2020; Geiduschek et al. 1990). Indeed, cases of this kind exist, including the TF1 protein of the *Bacillus subtilis* phage SPO1, a homolog of the widespread bacterial NAP HU (Greene et al. 1984). As further discussed below, TF1 is exceptional in having had its role in phage biology dissected in great detail. It is not, however, unique. Bioinformatic surveys have highlighted the presence of additional NAP homologs in other bacteriophages. A bioinformatic survey by the Frunzke lab, for example, found that actinophages commonly encode homologs of Lsr2, a xenogenic silencer prevalent across their actinobacterial hosts. However, the same authors did not find a single instance of a phage-encoded homolog of H-NS or MvaT in phage genomes from the Virus-Host database (Pfeifer et al. 2019). In fact, we are aware of only a single report of a phage encoding H-NS (Skennerton et al. 2011). Does this suggest that Lsr2 or actinophages are unusual and that, in general, phages rarely encode NAP homologs? Here, we describe the results of a systematic survey of >150,000 diverse phage genomes which reveals that some NAPs are, in fact, common constituents of bacteriophage genomes, supporting the notion that chromatin is a regular battleground in the evolutionary arms race between phages and their bacterial hosts.

## RESULTS

We consolidated data from different genome repositories to build a non-redundant database of 162,864 phage genomes (see Methods, Tables S1,2), cleaned to remove a variety of contaminants commonly found in phage databases, including plasmids and fragments of bacterial DNA (Table S3). By necessity, this is not an unbiased sample of global phage biodiversity but reflects sampling biases towards well-explored environments, notably the human gut.

We then curated a set of HMM models (see Methods) to survey these phage genomes for the presence of 15 different types of NAP (Table S4). There is no clear dividing line in what constitutes a NAP versus any other DNA-binding protein (Dorman et al. 2020). The set of NAPs we consider here therefore has no claim to being comprehensive, but it does contain major classes of proteins previously described as NAPs, including H-NS, HU, Lsr2, Fis, and bacterial histones (Table S4). As a control, we included two NAPs found exclusively in archaea: Alba and Cren7. We find neither protein in any of the phage genomes examined here (Table S4). A small fraction (0.6%, N=1,026) of entries in the phage database consists of phage-plasmids but none of these encode any of the NAPs studied here.

In order to examine the evolutionary history of phage-encoded NAPs, and draw links between phage and host NAP biology, we also surveyed 50,639 bacterial genomes, a phylogenetically balanced subset of the GTDB database (Parks et al. 2021), assembled as described previously (Strock et al. 2025).

### Nucleoid-associated proteins are common in phage genomes

Across our phage genome database, we find 4,454 NAPs in 4,241 phage genomes; this means that 2.6% of phages in the database have at least one NAP. A large majority of the hits (92.7%) belong to the HU family of proteins (Figure 1A,B, Tables S2,4).

**Figure 1.**
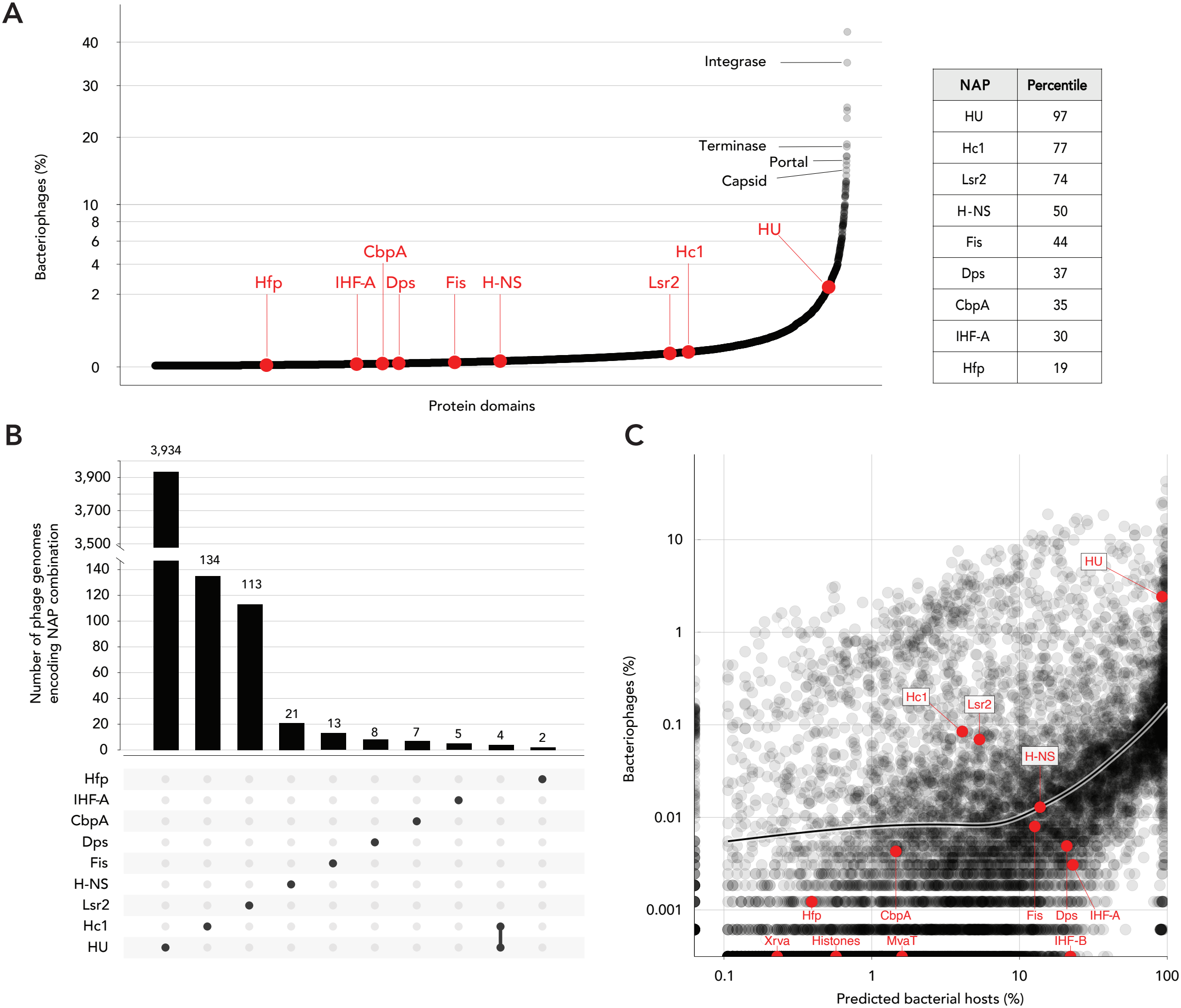
Nucleoid-associated proteins abundance in bacteriophage genomes. **A.** Abundance of all HMM models from the Pfam-A database (black dots) and of domains associated with NAPs (red dots), ranked according to their abundance in our integrated phage database. The percentile corresponding to each NAP within this distribution is indicated in the table on the right-hand side. **B.** Abundance and co-occurrence of NAPs across phage genomes. **C.** Abundance of Pfam-A domains in phage genomes and in the genomes of their bacterial hosts. NAPs are highlighted in red. The black line indicates the LOWESS regression fit.

Is 2.6% a fraction that is unexpectedly large, unexpectedly small, or just what we would expect by chance? Phage genomes are exceptionally dynamic and regularly integrate genetic material from their hosts into their own genomes (Hatfull 2008). While those acquisitions represent critical raw material for evolutionary innovation, most genes that are picked up probably do not provide an immediate benefit and their stay in the phage genome is consequently short. Assuming an approximately random sampling process, we would expect to see NAP genes being picked up by phages roughly in line with how common they are across the genomes of their bacterial hosts. To investigate whether this is the case here, we surveyed the genomes of all phages and all their predicted bacterial hosts in our databases (see Methods regarding host prediction) for all protein domain models in the Pfam A database. As anticipated, the majority (62.6%) of Pfam domains are present in only a small fraction of all phage genomes (≤0.03%, Figure 1A). In the context of phage genomic diversity, HU is unusually common (97^th^ percentile, Figure 1A). Two other NAPs – Lsr2 and Hc1 – while more than an order of magnitude less common than HU, are also present at comparatively high frequency (0.07 and 0.08% of phage genomes respectively). Importantly, these three NAPs are also common relative to their abundance in bacterial host genomes (Figure 1C, Figure S1), suggestive of selective retention. We will therefore focus detailed exploration on this set. Interestingly, although H-NS might be considered a prime candidate for co-option by phage, for example in the context of counter-silencing, we only find 21 instances of phages encoding H-NS. This is in contrast to their regular appearance on plasmids (Takeda et al. 2011; Fitzgerald et al. 2020), including 52 instances of plasmids that we removed as contaminants from our database.

### Phage homologs of HU

HU is the most common bacterial NAP in phylogenetic terms, found in ∼90% of bacterial genomes in our database (Figure S1). In many bacteria, it is also the most common in terms of protein abundance (Müller et al. 2020). The two HU paralogs in *E. coli* (HupA and HupB) dimerize to bind DNA non-specifically, with a mild preference for AT-rich DNA (Prieto et al. 2012), and, like histones in eukaryotes, constrain negative supercoiling (Broyles and Pettijohn 1986). Their deletion affects replication, transcription, recombination and DNA repair (Berger et al. 2010; Stojkova et al. 2019; Huisman et al. 1989), a pleiotropic impact that reflects their abundance as well as binding behaviour.

To our knowledge, there is only one prior example of a phage-encoded HU homolog that has been characterized experimentally: TF1 from the SPO1 phage of *B. subtilis.* This one example, however, has been dissected exceedingly well. TF1 is highly expressed during, and essential for, infection (Sayre and Geiduschek 1988). Enabled in part by the substitution of a conserved arginine (R61F, Figure 2A) (Geiduschek et al. 1990), TF1 preferentially binds to sequences that contain hydroxymethyluracil, which globally replaces thymine in the SPO1 genome (Greene et al. 1986; Greene and Geiduschek 1985). As a result, TF1 can effectively discriminate phage from host genome, binding to the former but not the latter.

**Figure 2.**
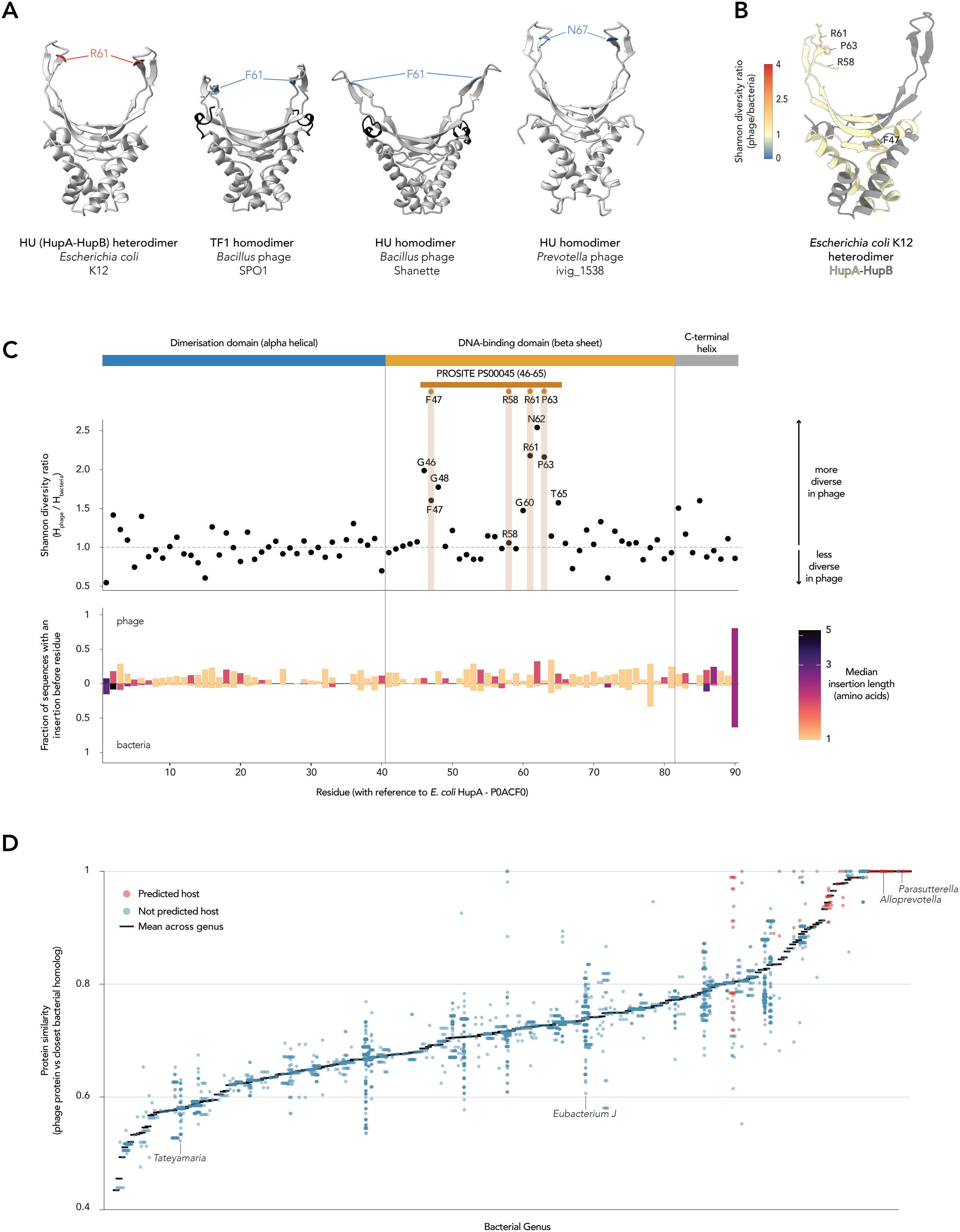
Sequence features of phage HU homologs. **A.** Structures of HU dimers from bacteria and phages, predicted using AlphaFold3. The residue at position 61 (or the homologous position R67 in Prevotella) is highlighted in red when corresponding to an arginine and in blue when corresponding to a phenylalanine or an asparagine. C-terminal extensions found in phage proteins are shown in black. **B.** Shannon diversity ratio between phage and bacterial HU sequences, mapped onto the AlphaFold3-predicted structure of the *E. coli* K12 HupA–HupB heterodimer. Residues known to be essential for HU function in E. coli are labelled. **C.** Per-residue comparison of phage and bacterial HU sequences, using *E. coli* K12 HupA (UniProt ID: P0ACF0) as a reference. Top: schematic representation of the three main domains of the protein, the PROSITE PS00045 signature (residues 46–65), and residues known to be essential for the function of HupA. Middle: Shannon diversity ratio (Hphage/Hbacteria) at each position along HupA (see Methods for how diversity was computed). Values above 1 indicate higher sequence diversity in phage HU proteins compared to their bacterial counterparts. Bottom: distribution of insertions along the sequence. Bar height indicates the proportion of sequences carrying an insertion before the corresponding residue (phage sequences above the horizontal axis, bacterial sequences below), and bar colour indicates the median insertion length. **D.** Similarity scores between individual phage HU proteins and their closest bacterial homologs based on a joint protein tree (see Methods), grouped by bacterial Genus. Scores are shown in red when the closest bacterial homolog is encoded by a predicted host of the corresponding phage (at the genus level) and in blue otherwise. Black horizontal bars indicate the mean similarity score for each Genus.

We find four additional instances in our database where phage HU homologs exhibit the same R61F substitution along with a short C-terminal extension that is also found in TF1. All four instances are from phages infecting Bacillus species: CampHawk, JL, Shanette, and CP51 (Figure 2A, Figure S2A,B). In addition, 141 phages predicted to infect *Prevotella* bacteria carry HU homologs where the arginine has been replaced by an asparagine instead of a phenylalanine (Figure 2A, Figure S2C,D).

In total, less than 5% of phage HU homologs show divergence at R61. Does this mean that altered DNA-binding behaviour is an atypical evolutionary pathway for HU proteins in phages? Are there other hotspots of amino acid diversification? To address these questions, we systematically compared amino acid diversity in phages and bacteria across the entire length of the protein. We find conspicuous hotspots of elevated diversity in phage at or around residues that are known to be critical for DNA binding (Figure 2B,C), including in direct vicinity of R61, suggesting that phage homologs of HU have repeatedly evolved towards altered DNA-binding capacity. In addition, we find that, across more or less the whole protein, phage homologs of HU carry insertions much more commonly than bacterial HUs (Figure 2C). Whether this reflects relaxed or positive selection remains to be established.

The majority of phage HU proteins are substantially diverged from their closest bacterial homologs (Figure 2D). In only 5.4% of cases is the phage HU 100% identical to its closest bacterial ortholog. In these instances, the closest homolog is often found in a predicted host (Figure 2D), suggesting recent acquisition. The balance between recent pick-ups and sequence-divergent homologs varies substantially across different bacterial host clades: some, like *Parasutterella* and *Alloprevotella* phages, largely encode homologs identical to a bacterial HU, whereas sequence-divergent HUs are common, for example, in *Eubacterium J* and *Tateyamaria* phages (Figure 2D).

Among the phages that encode HU are a number of well-studied examples, including the Twort phage (Twort 1915), the SPβ and PBS1 phages of *B. subtilis,* and several phages trialled for biomedical applications (e.g. P100, A511, and EFDG1, see Table S2). But, beyond individual examples, can we say something more systematic about the types of phages that encode HU? To investigate how HU homologs map onto known phage taxonomy, we built a network of phage genomes using vContact2 (see Methods). Strikingly, HU-encoding phages (and NAP-encoding phages more generally, Figure S3), are largely found outside the taxonomic diversity catalogued by the International Committee on Taxonomy of Viruses (ICTV). Of 999 total clusters in our network, 703 clusters contain at least one phage classified by ICTV (MSL39_v1). 248 clusters contain an HU-encoding phage. But the overlap between the two clusters is small: 85% of HU-positive clusters do not contain any ICTV-classified phage (Figure 3A).

**Figure 3.**
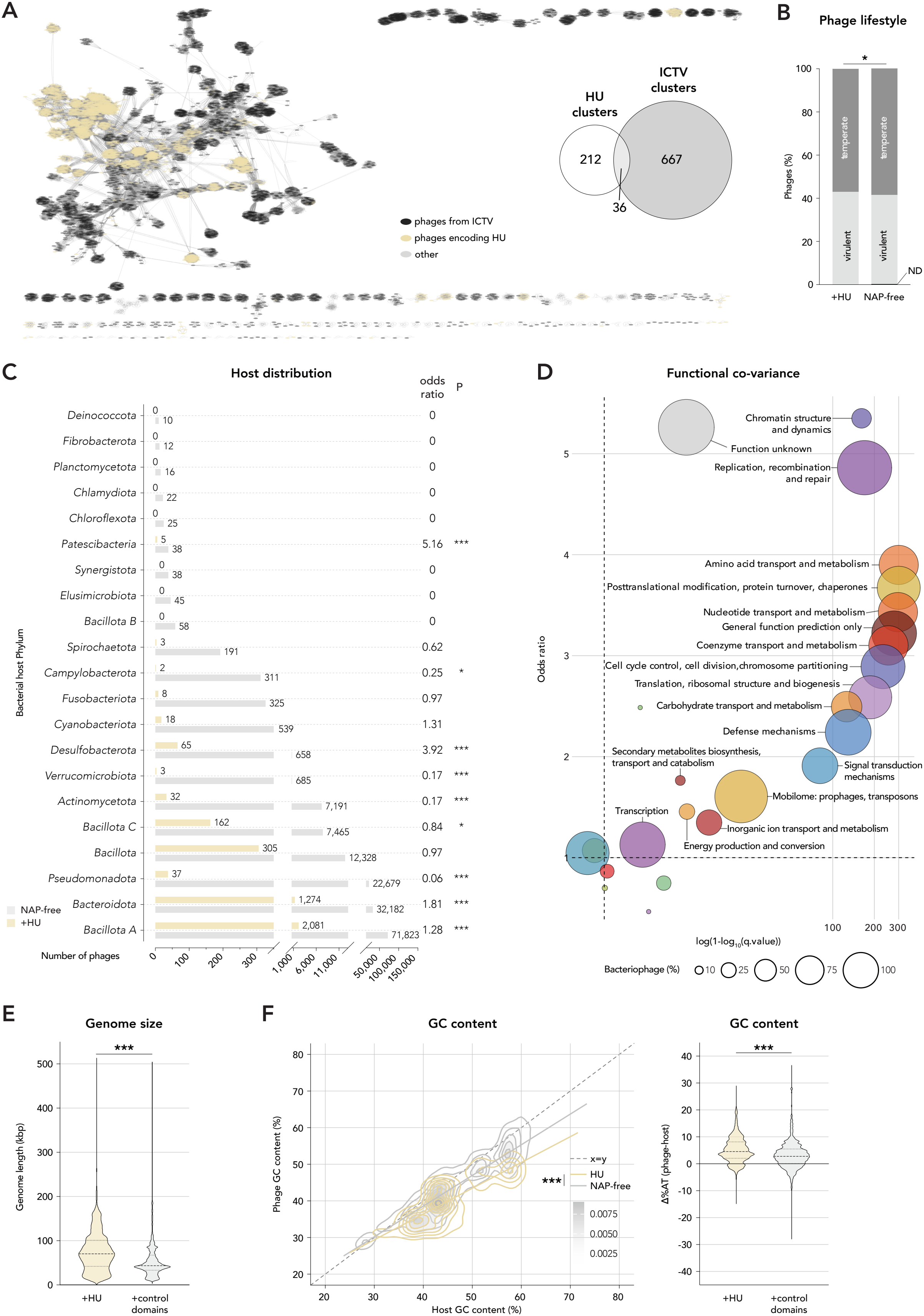
Characteristics of phage genomes encoding HU. **A**. Taxonomic network of phages in the database, highlighting phages that encode HU (yellow nodes) and those from the ICTV database (black nodes). Grey edges represent relationships between phages based on the number of shared protein clusters (see Methods). The Venn diagram on the right shows the number of clusters shared between ICTV phages and phages encoding HU. **B.** Predicted lifestyles of bacteriophages encoding HU and of bacteriophages encoding none of the NAPs investigated in this study (NAP-free). ND: not determined. Statistics: Fisher test, p-value < 0.04. **C.** Predicted bacterial host phyla of phages encoding HU (yellow bars) and encoding none of the main NAPs investigated in this study (NAP-free, grey bars). The number of phages is indicated next to each bar. For each Phylum, the odds ratio and statistical significance of the association are indicated on the right, as determined by a Fisher test comparing the two groups (* p-value < 0.05; ** p-value < 0.01; *** p-value < 0.005). **D.** Functional categories (COGs) of genes co-occurring with HU across bacteriophage genomes. Bubble size is proportional to the percentage of phages encoding HU carrying at least one gene assigned to the corresponding category. **E.** Genome length of phages encoding HU (yellow) and phages encoding one of the ten control domains, defined as Pfam domains with an abundance similar to HU in the bacteriophage database (grey, see main text). Statistics: Mann-Whitney test, p-value < 2.2×10^-16^. **F.** Left: GC content of bacteriophage genomes encoding HU (yellow) and bacteriophages encoding none of the studied NAPs (NAP-free, grey), relative to the GC content of their predicted bacterial host. Linear regressions for each group of phages are represented by solid lines. Statistics: analysis of covariance, p-value < 2.2×10^-16^. Right: Difference in AT content between phage genomes and their predicted bacterial hosts for hages encoding HU (yellow) and phages encoding one of the ten control domains, defined in panel E (grey). Statistics: Mann-Whitney test, p-value < 2.2×10^-16^.

In the absence of ICTV assignments, to learn more about the bulk of phages that encode HU, we analysed phage genomes using geNomad (see Methods). This allowed us to assign a high-level taxonomic label to 87% (N=3,430) of the phages encoding HU, all of which are predicted to belong to class *Caudoviricetes* (Table S2). More granular classification, however, was rarely possible. We could assign family-level status to only 4% of HU-encoding phages (3.7% *Herelleviridae*, 0.08% *Ackermannviridae*, 0.06% *Crassvirales*). In short, most HU homologs belong to phages from a poorly characterized slice of phage genomic diversity.

To remedy, at least in part, our lack of prior knowledge about these phages, we predicted their bacterial hosts using iPHoP (Roux et al. 2023), and phage lifestyle (temperate versus virulent) using PhaTYP (Shang et al. 2022) (see Methods). We find that HU-encoding phages are predicted to infect mainly bacteria from the *Bacteroidota* and *Bacillota_A* phyla (Figure 3C) and show no strong enrichment to belong to virulent or temperate phages compared to phages without any NAP (Figure 3B).

To learn more about the functional context in which phage HUs might be deployed, we asked whether HU homologs co-occur with – or, in fact, statistically avoid – specific other types of protein across phage genomes. Given the mosaic nature and non-tree-like evolution of phage genomes, it is difficult to properly control for relatedness in this type of covariance analysis, but – as a first pass – this analysis might provide valuable pointers to the functional context in which phage HUs act. For expedience, we use the automated homology mapping tool eggNOG (Hernández-Plaza et al. 2025; Cantalapiedra et al. 2021) for this purpose. Note here that homology assignments made by eggNOG can differ from our more conservative approach, as further discussed below.

Considering COG classifications, which are designed to capture broad functional categories, we find that HU-encoding phages are particularly enriched for functions related to DNA transactions, particularly chromatin structure and dynamics (COG category B, Figure 3D) and replication, recombination and repair (COG L). Individual protein types that substantially contribute to these enrichments are highlighted in Figure S4 and include SMC proteins (present in 40.7% of HU-encoding genomes), as well as a range of nucleases and ligases (Figure S4).

The presence of NAPs may facilitate an increase in genome size and regulatory complexity, not only because they physically compact chromosomes into a smaller volume, but perhaps more so because they mask genomic information that, if freely accessible, would lead to deleterious effects (e.g. cryptic promoters). We therefore asked whether the genomes of HU-encoding phages are longer than phage genomes that do not encode HU. As longer genomes are *a priori* more likely to encode *any* given domain (including HU), we compared the length of HU-encoding genomes to the length of genomes that encode Pfam domains that are similarly widespread (±10 rank neighbours of HU in Figure 1A). We find that HU-encoding genomes are indeed longer than expected (Figure 3E). This need not be driven by HU enabling higher levels of compaction. Notably, TF1 in SPO1 is not a component of the mature virion (Geiduschek et al. 1990). Instead, HU might facilitate genome expansion by, for example, protecting the phage genome from host recognition during the infectious stage or by facilitating compartmentalized expression of the phage genome.

Finally, bacterial NAPs often bind genomic regions with elevated AT content, a property that might have evolved to suppress invasive elements. We therefore asked whether HU-encoding phage genomes have a GC content lower or higher than the host genome and whether this is different from phages that do not encode HU. Globally, as noted previously (Simón et al. 2021; Almpanis et al. 2018), we find that the GC content of phage genomes is highly correlated to – but systematically lower than – the GC content of the predicted host (Figure 3F). This difference is even more pronounced for HU-encoding phages, although the size of the effect appears relatively small (Figure 3F).

### Phage homologs of Lsr2

Lsr2 is principally known for its role as a xenogenic silencer in Actinomycetota (Gordon et al. 2008; Chen et al. 2008), where it restricts access to DNA and inhibits transcription (Colangeli et al. 2007). Lsr2 of *Mycobacterium tuberculosis*, one of the model species of this phylum, exhibits a preference for AT-rich DNA typical of horizontally transferred genes (Gordon et al. 2010). Prior work by the Frunzke lab found Lsr2 homologs to be common in actinophages (Sharma et al. 2021; Pfeifer et al. 2019) and -prophages (Pfeifer et al. 2016). Commonly, these phages encode truncated version that only retain the oligomerization domain and might therefore interfere with silencing: they oligomerize with host Lsr2 and thereby compromise its ability to bind DNA (Dulberger et al. 2023).

Echoing these earlier surveys, we find Lsr2 to be widespread in – and in fact restricted to – phages infecting *Actinomycetota* bacteria (Figure 4C). Consistent with prior work (Sharma et al. 2021), Lsr2-encoding phages mostly originate from soil environments, and are well covered by ICTV: 17 of the 18 clusters in which we find Lsr2 also contain ICTV-classified phages (Figure 4A). geNomad predicts 112 (99%) of Lsr2-encoding phages to be *Caudoviricetes* (22 *Vilmaviridae*, 20 *Stanwilliamsviridae*, 5 *Orlajensenviridae*, 1 *Herelleviridae*, with 64 phage genomes lacking a discernible family affiliation).

**Figure 4.**
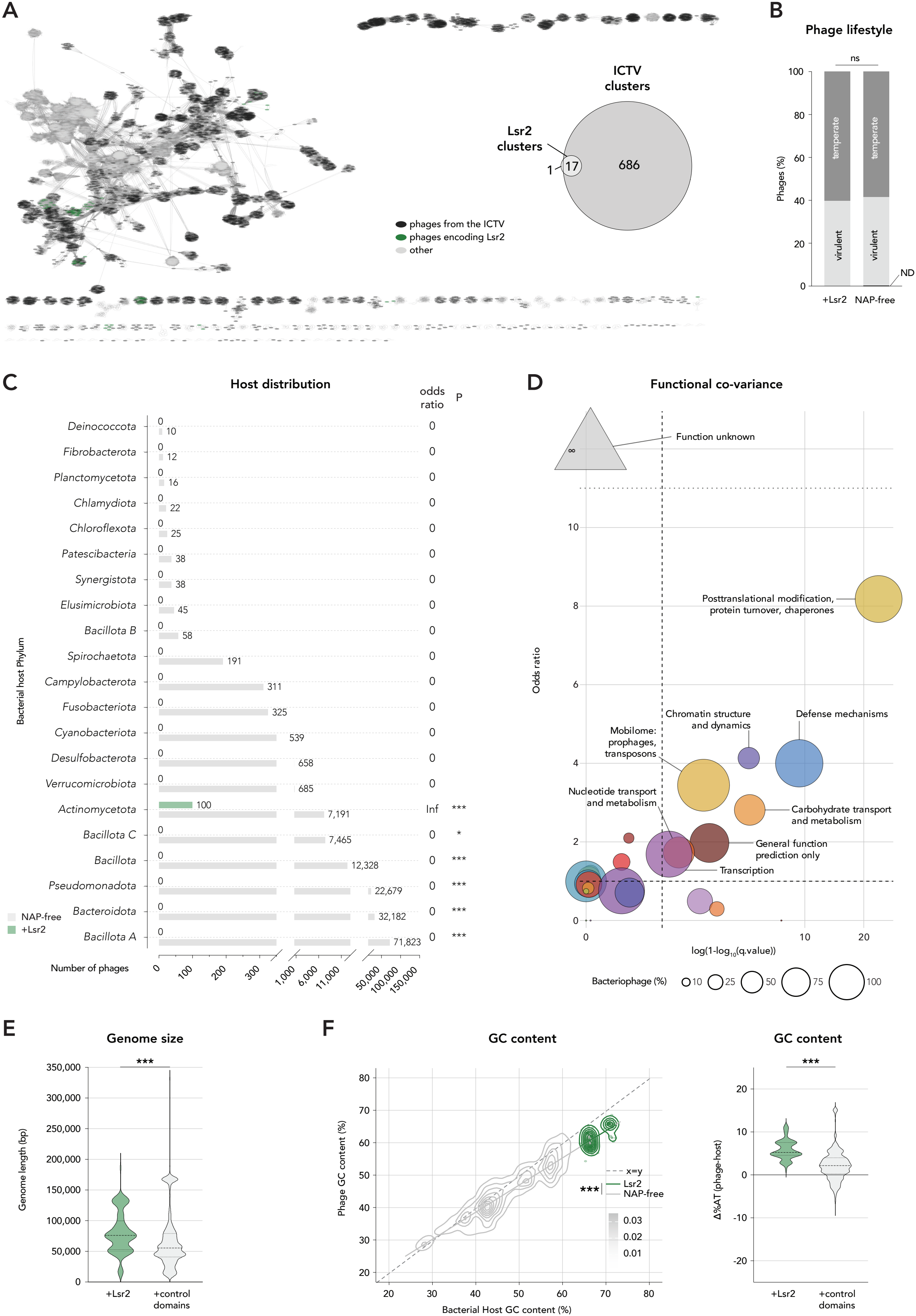
Characteristics of phage genomes encoding Lsr2. **A.** Taxonomic network of phages in the database, highlighting phages that encode Lsr2 (green nodes) and those from the ICTV database (black nodes). Grey edges represent relationships between phages based on the number of shared protein clusters (see Methods). The Venn diagram on the right shows the number of clusters shared between ICTV phages and phages encoding Lsr2. **B.** Predicted lifestyles of bacteriophages encoding Lsr2 and of bacteriophages encoding none of the NAPs investigated in this study (NAP-free). ND: not determined. Statistics: Fisher test, p-value = 0.77. **C.** Predicted bacterial host phyla of phages encoding Lsr2 (green bars) and encoding none of the main NAPs investigated in this study (NAP-free, grey bars). The number of phages is indicated next to each bar. For each Phylum, the odds ratio and statistical significance of the association are indicated on the right, as determined by a Fisher test comparing the two groups (* p-value < 0.05; ** p-value < 0.01; *** p-value < 0.005). **D.** Functional categories (COGs) of genes co-occurring with Lsr2 across bacteriophage genomes. Bubble size is proportional to the percentage of phages encoding Lsr2 carrying at least one gene assigned to the corresponding category. **E.** Genome length of phages encoding Lsr2 (green) and phages encoding one of the ten control domains, defined as Pfam domains with an abundance similar to Lsr2 in the bacteriophage database (grey, see main text). Statistics: Mann-Whitney test, p-value < 3.3×10-8. **F.** Left: GC content of bacteriophage genomes encoding Lsr2 (green) and phages encoding none of the studied NAPs (NAP-free, grey), relative to the GC content of their predicted bacterial host. Linear regressions for each group of phages are represented by solid lines. Statistics: analysis of covariance, p-value < 2.2×10-16. Right: Difference in AT content between phage genomes and their predicted bacterial hosts for phages encoding Lsr2 (green) and phages encoding one of the ten control domains, defined in panel E (grey). Statistics: Mann-Whitney test, p-value < 2.2×10-16.

In contrast, actinophages from the human gut microbiome, of which our database contains many (N=2,496), only very rarely (N=3) encode Lsr2. This might explain why, unlike prior work (Sharma et al. 2021), we find no tendency for Lsr2-encoding phages to be temperate rather than lytic (Figure 4B). As is the case for HU, phages that encode Lsr2 tend to have longer genomes with stronger divergence in GC content compared to their bacterial hosts (Figure 4E,F).

As highlighted previously (Sharma et al. 2021), Lsr2-encoding phages are uniquely associated with the transcriptional regulator WhiB, the C-terminal domain of the ribosomal protein L7/L12 (Figure S5) and a specific family of integrases (4QPDM). In addition, we find that Lsr2 co-occurs more commonly than expected with proteins involved in chromatin structure and dynamics (COG category B, Figure 4D), driven in particular by co-occurrence with Dps/ferritin homologs (COG0783, Figure S5), most of which were not captured by our more conservative HMM model (Table S4, see Discussion). We also find a strong enrichment for proteins thought to function in defence, including several endo- and exonucleases (Figure 4D, Figure S5). Most strikingly, however, we detect an enrichment for protein folding, turnover, and modification (COG category O), with a substantial contribution from proteins involved in redox metabolism, including glutaredoxin, thioredoxin, and the chaperedoxin CnoX (Figure 4D, Figure S5). The common thread that might connect those COG enrichments is oxidative stress. WhiB in *M. tuberculosis* is redox-sensitive (Singh et al. 2009), gluta-/thioredoxins are intimately involved in reducing the impact of reactive oxygen species, and Dps domains can have protective effects both through ferroxidase activity and through binding and shielding of DNA (Choi et al. 2000); indeed, Lsr2 from *Mycobacterium tuberculosis* has been suggested to protect DNA against oxidative stress during macrophage infection in a manner similar to Dps (Colangeli et al. 2009). It is conceivable, then, that phage Lsr2 either modulates the host response to oxidative stress or contributes to the protection of the phage genome from the same stress that its host experiences inside the macrophage, in effect mimicking the host response to oxidative stress.

Comparing amino acid diversity between phage and bacterial Lsr2 homologs, we note three major areas of phage-specific diversification: the very N-terminus, the centre of the Lsr2 oligomerization domain, and two key arginines in the DNA-binding domain (R97, R99, Figure 5A,B). In mycobacteria, these areas chiefly contribute to divergence from the bacterial host Lsr2 (Figure 5C). Variation involving the most N-terminal residues is intriguing because it has been suggested that proteolytic cleave of the first three residues of Lsr2 is required for oligomerization (Summers et al. 2012). The second hotspot, broadly located between F25 and R45, is part of the Lsr2 oligomerization domain and includes two residues, D28 and R45, where alanine mutagenesis in *M. tuberculosis* resulted in loss of oligomerization potential (Chen et al. 2008). Finally, replacement of the RGR motif at residues 97-99 by AGA abolishes the capacity of *M. tuberculosis* Lsr2 to bind DNA (Gordon et al. 2011). From this, it appears reasonable to conclude that phage Lsr2 homologs have frequently diverged to alter either DNA-binding or oligomerization potential. The latter might point to phage Lsr2 being deployed to compromise the ability of host Lsr2 to form oligomers. We speculate that the higher rate of insertions in phage Lsr2 observed across the first ∼20 residues (Figure 5B) might similarly compromise oligomerization capacity.

**Figure 5.**
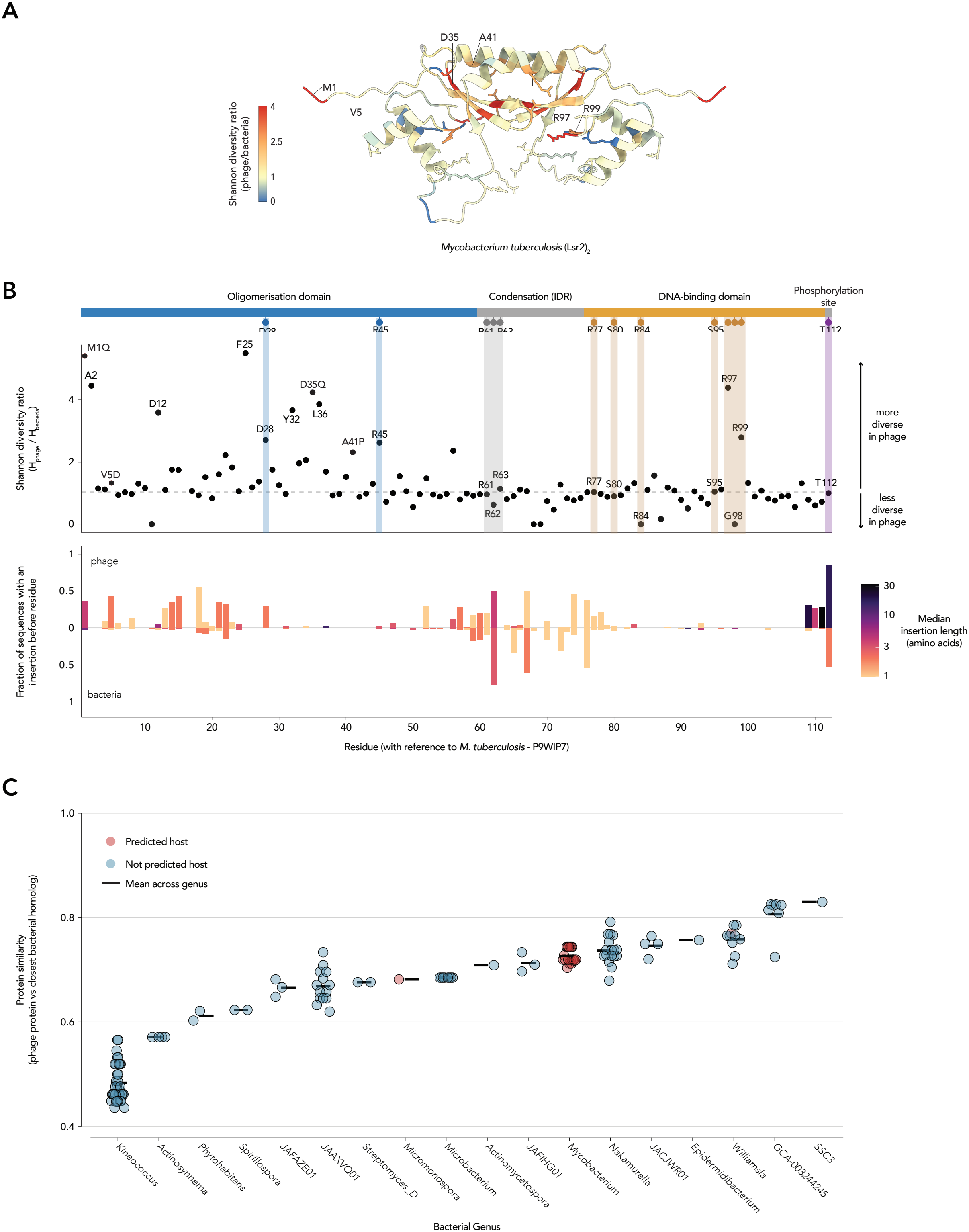
Sequence features of phage Lsr2 homologs. **A.** Shannon diversity ratio between phage and bacterial Lsr2 sequences, mapped onto the AlphaFold3-predicted structure of the *Mycobacterium tuberculosis* homodimer. **B.** Per-residue comparison of phage and bacterial Lsr2 sequences, using *Mycobacterium tuberculosis* Lsr2 (UniProt ID: P9WIP7) as a reference. Top: schematic representation of the three main domains of the protein. Middle: Shannon diversity ratio (Hphage/Hbacteria) at each position along Lsr2 (see Methods for how diversity was computed). Values above 1 indicate higher sequence diversity in phage Lsr2 proteins compared to their bacterial counterparts. Bottom: distribution of insertions along the sequence. Bar height indicates the proportion of sequences carrying an insertion before the corresponding residue (phage sequences above the horizontal axis, bacterial sequences below), and bar colour indicates the median insertion length. **C.** Similarity scores between individual phage Lsr2 proteins and their closest bacterial homologs based on a join protein tree (see Methods), grouped by bacterial Genus. Scores are shown in red when the closest bacterial homolog is encoded by a predicted host of the corresponding phage (at the Genus level) and in blue otherwise. Black horizontal bars indicate the mean similarity score for each Genus.

### Phage homologs of Hc1

Bacterial Hc1 is predominantly found in Chlamydiota and has been partially characterized in the model species of this clade, *Chlamydia trachomatis*. Its unusually high lysine content (36 of 125 residues, 29%, are lysines) is reminiscent of eukaryotic H1 (Hackstadt et al. 1991). Hc1 appears to act as a “DNA glue”: heterologous expression in *E. coli* triggers severe nucleoid compaction (III et al. 1992), it strongly represses transcription *in vitro* (Pedersen et al. 1994), and is likely responsible for genome compaction in elementary bodies, the compact dispersal form of Chlamydia. Hc1 was recently identified in moraphages (marine jumbo phages), which infect *Bacteroidota* bacteria (Perez-Hernandez et al. 2025).

Our survey detects a comparatively large number of Hc1 homologs in phage genomes (N=138; 77^th^ percentile). These phages are predominantly predicted to infect bacteria from the *Bacteroidota* phylum (Figure 6C). Similar to observations for HU and Lsr2 (see above), the presence of Hc1 is associated with a greater GC content differential between the phage and its predicted host (Figure 6F). This differential is rather small, as is the tendency for Hc1-encoding phage genomes to be longer than control genomes (Figure 6E).

**Figure 6.**
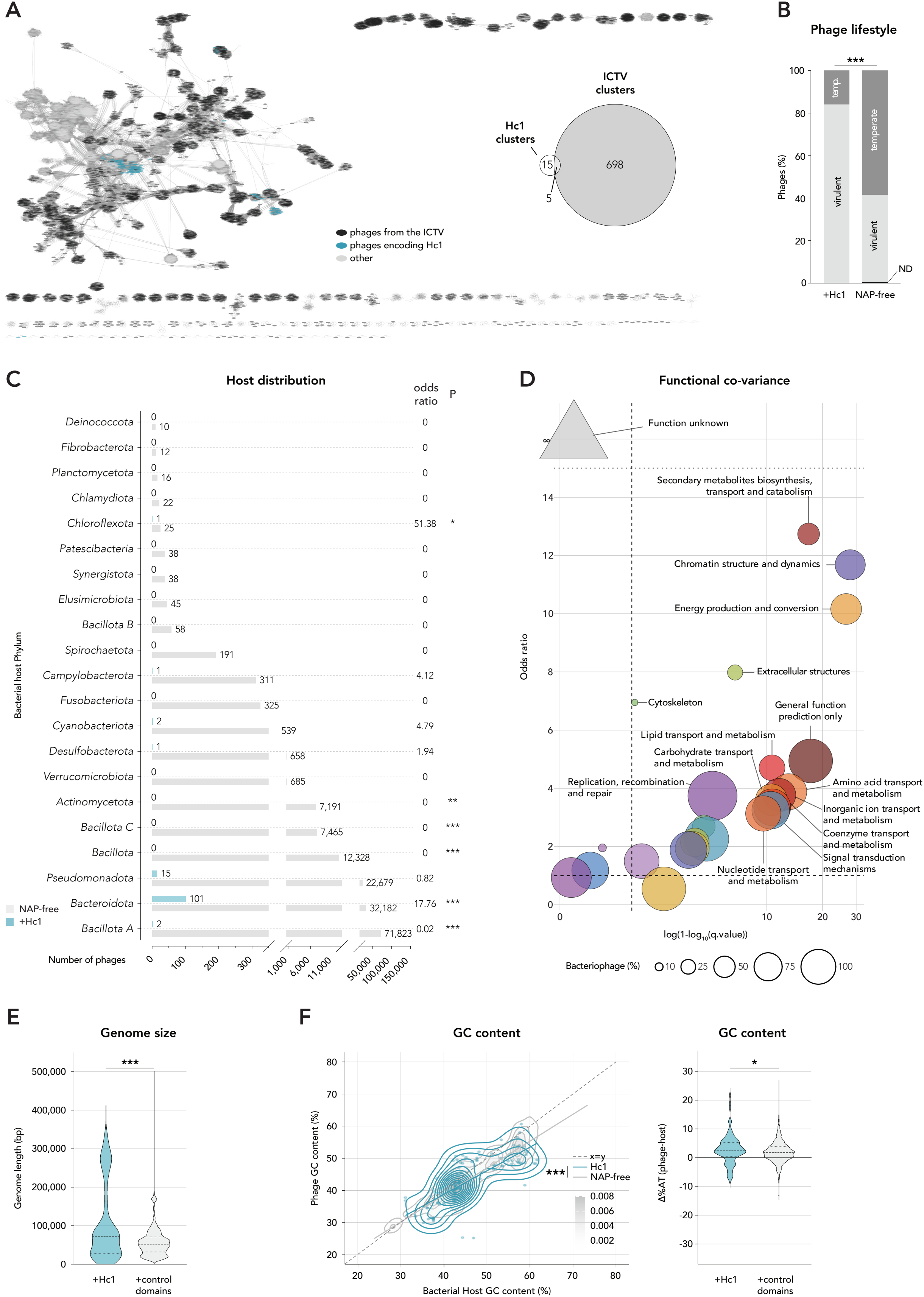
Characteristics of phage genomes encoding Hc1. **A.** Taxonomic network of phages in the database, highlighting phages that encode Hc1 (blue nodes) and those from the ICTV database (black nodes). Grey edges represent relationships between phages based on the number of shared protein clusters (see Methods). The Venn diagram on the right shows the number of clusters shared between ICTV phages and phages encoding Hc1. **B.** Predicted lifestyles of bacteriophages encoding Hc1 and of bacteriophages encoding none of the NAPs investigated in this study (NAP-free). ND: not determined. Statistics: Fisher test, p-value = 5.8×10-25. **C.** Predicted bacterial host phyla of phages encoding Hc1 (blue bars) and encoding none of the main NAPs investigated in this study (NAP-free, grey bars). The number of phages is indicated next to each bar. For each Phylum, the odds ratio and statistical significance of the association are indicated on the right, as determined by a Fisher test comparing the two groups (* p-value < 0.05; ** p-value < 0.01; *** p-value < 0.005). **D.** Functional categories (COGs) of genes co-occurring with Hc1 across bacteriophage genomes. Bubble size is proportional to the percentage of phages encoding Hc1 carrying at least one gene assigned to the corresponding category. **E.** Genome length of phages encoding Hc1 (blue) and phages encoding one of the ten control domains, defined as Pfam domains with an abundance similar to Hc1 in the bacteriophage database (grey, see main text). Statistics: Mann-Whitney test, p-value = 1.5×10-5. **F.** Left: GC content of bacteriophage genomes encoding Hc1 (blue) and phages encoding none of the studied NAPs (NAP-free, grey), relative to the GC content of their predicted bacterial host. Linear regressions for each group of phages are represented by solid lines. Statistics: analysis of covariance, p-value < 2.2×10-16. Right: Difference in AT content between phage genomes and their predicted bacterial hosts for phages encoding Hc1 (blue) and phages encoding one of the ten control domains, defined in panel E (grey). Statistics: Mann-Whitney test, p-value = 0.03.

Hc1-encoding phages are poorly characterized in taxonomic terms: only five out of twenty clusters in our network also encode an ICTV phage (Figure 6A). geNomad predictions are largely limited to the class level (66% *Caudoviricetes*), with only a few phages having a family-level attribution (9 *Schitoviridae*, 1 *Kyanoviridae*). In contrast to the NAPs discussed above, Hc1-encoding phages are strongly biased towards a virulent lifestyle (Figure 6B) and are particularly prominent in Jumbo phages, where they might contribute to the formation of nucleus-like structures, as previously suggested (Perez-Hernandez et al. 2025).

Hc1 too co-occurs more commonly than expected with proteins involved in chromatin structure and dynamics (COG B, Figure 6D). Notably, based on eggNOG annotations, a significant fraction (30%) of Hc1 phages encodes HU highlighting that some phages might encode complex chromatinization/chromatin manipulation toolkits. These phages are spread across the network, rather than clustered, supporting a genuine functional association rather than phylogenetic drag. Also noteworthy is covariance with a number of proteins involved in DNA repair functions, including a unique association with Formamidopyrimidine-DNA glycosylase (Figure S6). At present, the functional relevance of these associations remains opaque.

A single residue, R50, stands out when comparing sequence diversity between phage and bacteria, exhibiting a Shannon diversity 19-fold higher in phages (Figure 7A,B). Unfortunately, as we lack functional data on Hc1 at amino-acid level resolution, the significance of this hotspot is not obvious.

**Figure 7.**
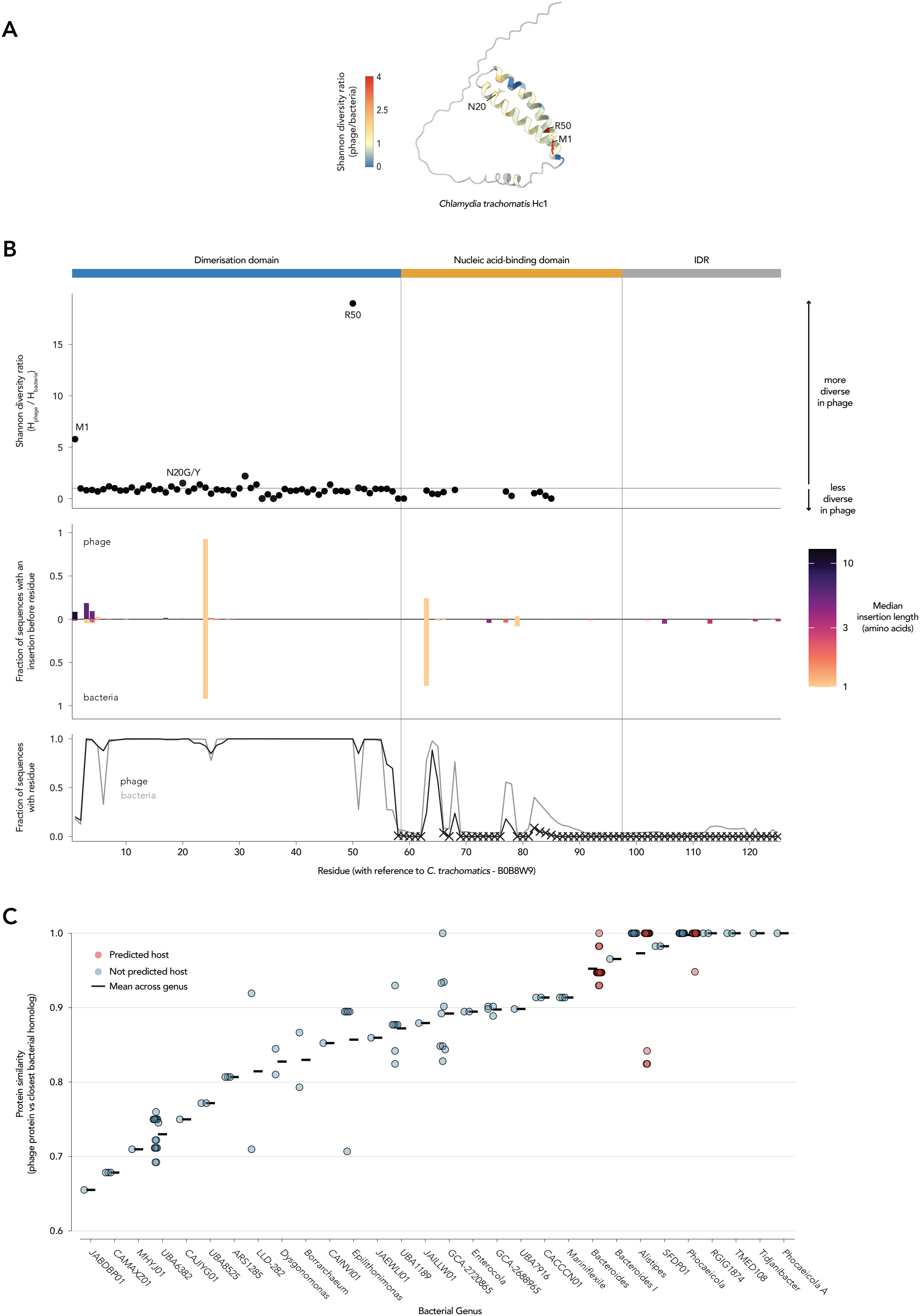
Sequence features of phage Hc1 homologs. **A.** Shannon diversity ratio between phage and bacterial Hc1 sequences, mapped onto the AlphaFold3-predicted structure of the *Chlamydia trachomatis* monomer. **B.** Per-residue comparison of phage and bacterial Hc1 sequences, using *Chlamydia trachomatis* Hc1 (UniProt ID: B0B8W9) as a reference. 1rst panel: schematic representation of the three main domains of the protein. 2nd panel: Shannon diversity ratio (Hphage/Hbacteria) at each position along Hc1 (see Methods for how diversity was computed). Values above 1 indicate higher sequence diversity in phage Hc1 proteins compared to their bacterial counterparts. 3rd panel: distribution of insertions along the sequence. Bar height indicates the proportion of sequences carrying an insertion before the corresponding residue (phage sequences above the horizontal axis, bacterial sequences below), and bar colour indicates the median insertion length. 4th panel: Proportion of phage (black line) and bacterial (grey line) sequences containing an amino acid residue at each alignment position. Crosses indicate positions at which no phage sequence contains a residue. **C.** Similarity scores between individual phage Hc1 proteins and their closest bacterial homologs based on a joint protein tree (see Methods), grouped by bacterial Genus. Scores are shown in red when the closest bacterial homolog is encoded by a predicted host of the corresponding phage (at the Genus level) and in blue otherwise. Black horizontal bars indicate the mean similarity score for each Genus.

## DISCUSSION

Extending earlier work (Pfeifer et al. 2019; Geiduschek et al. 1990; Skennerton et al. 2011; Flores-Ríos et al. 2019), the results above demonstrate that NAPs are a common feature of phage genomes and support the notion that chromatin is a regular battleground in the evolutionary arms race between phage and their bacterial targets.

Our finding that 2.6% of phages encode homologs of bacterial NAPs represents a conservative lower-bound estimate of the number of phage that either chromatinize their own genome or seek to meddle with the chromatin of their hosts. The HMMs and length cut-offs we use here a geared towards increasing the probability of identifying genuine DNA-binding homologs of known bacterial NAPs. If we use a less stringent approach, e.g. using eggNOG (as we do for the covariance analyses above), we identify a larger set of putative NAP homologs in phages, but at the cost of decreased certainty about functional similarity. In particular, eggNOG identifies a considerable number of putative Dps homologs (N=573) but whether these all retain NAP properties or largely function as ferritin domains is not clear.

Our estimate is also conservative because we only consider homologs of 15 well-known NAPs and because our search strategy will miss instances of highly diverged homologs, including those where entire domains have been lost or truncated (Williamson and Free 2005; Dulberger et al. 2023).

The precise functions of these NAP homologs in each individual phage remain to be elucidated, a task made more difficult by the fact that a large fraction of the phage genomes that encode NAPs are poorly studied, with most falling outside known taxonomic boundaries.

While their functional roles must, in the absence of experimental confirmation, necessarily remain elusive, we want to highlight three aspects of our exploration that we find particularly intriguing. First, for both HU and Lsr2, where we have some understanding of how sequence maps to function, areas of elevated amino acid diversity are focused on residues known to matter for either DNA-binding or oligomerization. While this pattern is suggestive of adaptive divergence, it does not reveal whether these proteins evolve to bind the host genome or that of the phage itself. Given the precedence set by TF1, it will be interesting to establish in the future if the substitutions we observe enable preferential binding, for example via specific interactions with non-canonical nucleotides found in phage genomes.

Second, it is conspicuous that phages encoding either HU, Lsr2, or Hc1 consistently show a greater differential in phage-host GC content than phage genomes that do not encode NAPs. This may also point towards an interaction between the NAP and the phage (rather than the host) genome.

Finally, it is worth highlighting that phage NAPs regularly co-occur with other proteins linked to chromosome biology, including roles in DNA repair, recombination, chromatin structure and transcription. This might suggest that NAPs are deployed as part of an integrated program to establish or alter phage/bacterial chromatin states.

## METHODS

### Database compilation and cleaning

The phage database was assembled by integrating five publicly available datasets: International Committee on Taxonomy of Viruses (ICTV; MSL39_v1) (Simmonds et al. 2024), RefSeq (release 94) (Goldfarb et al. 2024), the Gut Phage Database (GPD) (Camarillo-Guerrero et al. 2021), a database of temperate phages captured by the temperate phage detection method (TemPhD) (Zhang et al. 2022), and a set of jumbo phage genomes (Weinheimer and Aylward 2022) (Table S1). Contigs belonging to the same genomes were concatenated. To reduce redundancy within the TemPhD dataset, the initial set of 192,326 genomes was reduced to 19,355 using MMseqs2 v14.7e284 (Steinegger and Söding 2017). To minimise bacterial contamination, sequences exceeding 1 Mb in length were excluded. Eukaryotic and archaeal viruses were subsequently removed through a three-step filtering procedure: (i) screening against the Virus–Host DB (Mihara et al. 2016), (ii) screening based on virus names, and (iii) identification of archaeal viruses using geNomad with the ‘--enable-score-calibration’ option (Camargo et al. 2024). geNomad predictions were also used to exclude sequences classified as plasmids or chromosomal elements (Table S3). To avoid the inadvertent exclusion of phage-plasmids, which exhibit both phage and plasmid characteristics, these elements were identified using tyPPing (Ilchenko et al. 2026) and retained in the database (Table S3). Proteomes corresponding to the remaining genomes were retrieved from their respective databases, except for those from the TemPhD dataset, for which protein-coding sequences were predicted using Prodigal (v2.6.3) (Hyatt et al. 2010). Default parameters were used, except for genomes shorter than 20,000 bp, for which Prodigal was run in metagenomic mode (‘-p meta’). Finally, genomes for which no proteins were predicted were excluded, yielding a final database comprising 162,864 phage genomes (Tables S1,S3) and 8,980,193 proteins.

The prokaryotic reference database was constructed using a phylogenetically balanced subset of the Genome Taxonomy Database (GTDB v214.1) established previously (Strock et al. 2025). Bacterial genomes with no associated protein sequences were excluded, yielding a final reference database comprising 50,639 bacterial and 3,706 archaeal genomes.

### Homology survey of NAPs

Alba, Cren7, H-NS, Hc1, HU, and Lsr2 proteins were identified in the phage database and in our prokaryotic reference dataset (Strock et al. 2025) using hidden Markov model (HMM) profiles from Pfam-A (release 35.0) and hmmsearch from the HMMER package (v3.3.2), with the --cut_ga option applied to ensure reproducibility. Bacterial histones were identified similarly using Pfam HMM profiles corresponding to known histone-fold domains [Histone (PF00125), CBFD_NFYB_HMF (PF00808), and DUF1931 (PF09123))] as done previously (Hocher et al. 2023). As no curated HMM profiles were available for CbpA, Dps, Fis, Hfp, IHF_A, IHF_B, MvaT, and XrvA, custom HMM profiles were constructed for each protein using hmmbuild (HMMER). A complete list of HMM hmmsearch parameters is provided in Table S4. All hmmsearch outputs were filtered to exclude proteins that were unusually small or large (size cut-offs are summarised in Table S4), as well as proteins predicted to contain more than one domain. Hits obtained using the Pfam HMM profiles Bac_DNA_binding (PF00216.24) and Histone_HNS (PF00816.24) were curated to remove sequences corresponding to IHF_A or IHF_B (for Bac_DNA_binding) and Hfp, MvaT, or XrvA proteins (for Histone_HNS).

### Phage network

To investigate the taxonomy of bacteriophages encoding the main NAPs (HU, Hc1 and Lsr2), their predicted proteomes were analysed using vContact2 (Bolduc et al. 2017), together with proteomes from ICTV phages, which have established and curated taxonomic assignments. In total, 883,290 proteins corresponding to 9,008 phage genomes were included in the vContact2 analysis. The resulting network was visualized using Cytoscape (Shannon et al. 2003) and further analysed using the RCy3 package in R (v.2.22.1) (Gustavsen et al. 2019).

### Host prediction

Host predictions for bacteriophages from the ICTV, RefSeq, and Jumbo phage databases were generated using iPHoP v1.3.3 (Roux et al. 2023). Bacterial host predictions for phages from the GPD and TemPhD databases had been generated previously. For GPD, host prediction relied on CRISPR–Cas spacer identification within a curated bacterial dataset using CrisprCasFinder (v2.0.2), followed by BLAST searches of the identified spacers against bacteriophage genomes (Camarillo-Guerrero et al. 2021), whereas host assignments for TemPhD were inferred by identifying bacterial genomes harbouring integrated prophages corresponding to TemPhD entries (Zhang et al. 2022). Predicted bacterial hosts were subsequently assigned a phylogenetic classification according to the Genome Taxonomy Database (GTDB; v214.1) (Parks et al. 2021). For phages from the TemPhD, host prediction consistency was assessed at the Genus level by comparing the host assigned to each cluster representative with those assigned to other members of the same MMseqs2 cluster. If more than 5% of the phages within a cluster were assigned to a different host Genus or if more than 10% of cluster members lacked host predictions, as well as for phages whose predicted hosts could not be assigned to a GTDB phylogeny or that lacked host predictions, cluster representatives were subjected to iPHoP for host prediction. Overall, this approach yielded host predictions for 93% of the phages in the database, whereas 7% remained without an assigned host.

### Lifestyle prediction

The lifestyle of bacteriophages was predicted using PhaTYP (Shang et al. 2022), except for phages from the TemPhD database, which were previously annotated as temperate. Overall, the phage database was predicted to comprise 58.4% temperate phages, 41.2% virulent phages, and 0.4% phages with an unassigned lifestyle.

### Phylogenetic trees

To identify phylogenetic neighbours of NAPs, protein sequences identified in the phage and prokaryotic databases were aligned using MAFFT (v7.505) (Katoh and Standley 2013) with the --auto and --reorder options. Phylogenetic trees were then inferred using FastTree (v2.1.11) (Price et al. 2010), inspected using iTOL (Letunic and Bork 2024), and the closest bacterial homologs of each phage protein were identified using the ape (v5.8) (Paradis and Schliep 2018) and Biostrings (v2.70.3).

### Prophage prediction

To identify bacterial NAPs encoded by prophages, all bacterial genomes were analysed with geNomad using the --enable-score-calibration option (v1.11.2, database v1.9) (Camargo et al. 2024). NAPs located within predicted prophage regions were subsequently excluded from the set of bacterial-encoded proteins.

### Co-occurrence analysis

All proteins in the phage database were functionally annotated using eggNOG-mapper (v2.1.3) (Hernández-Plaza et al. 2025; Cantalapiedra et al. 2021), with the aim of assigning each protein to a single orthologous group (OG) and to corresponding Clusters of Orthologous Genes (COG) functional categories. Overall, 58.6% of the submitted proteins yielded an eggNOG hit. For each NAP, phages encoding the NAP of interest were compared with all other phages in the database. NAP proteins were excluded prior to analysis, and phages with no remaining annotated proteins were discarded. For each phage, the presence or absence of each OG and COG functional category was recorded based on the presence of at least one corresponding protein. OGs associated with multiple COG functional categories contributed to each of their respective categories. OGs occurring in fewer than five phages were excluded from statistical testing.

Associations between NAP occurrence and the presence of individual OGs or COG functional categories were assessed using Fisher tests. Zero counts in contingency tables resulting in odds ratios of zero or infinity are represented separately in the relevant plots. P-values were adjusted for multiple testing using the Benjamini–Hochberg procedure, with an adjusted P-value (q-value) < 0.05 considered statistically significant. As host identity, phage taxonomy and genome size were not accounted for in these analyses, the observed associations may partly reflect differences in host range, phylogenetic relatedness or genome size among NAP-encoding and non-NAP-encoding phages.

### Comparative sequence analysis of phage and bacterial NAPs

Phage and bacterial NAPs previously identified were jointly aligned using MAFFT (v7.505) (Katoh and Standley 2013) with the --auto and --reorder options. Phage-specific sequence features were investigated by comparing the phage and bacterial datasets using the following bacterial reference proteins: P9WIP7 for Lsr2, P0ACF0 for HU, and WP_009872121.1 from assembly GCF_000012125.1 for Hc1, the latter sharing 98.4% sequence identity with B0B8W9. Alignment columns in which the reference sequence contained an amino acid residue were used to define reference positions. All remaining columns were treated as insertions and assigned to the next reference residue.

At each reference position, Shannon entropy (H) was calculated separately for the phage and bacterial datasets based on amino acid frequencies, excluding gaps. Because entropy estimates scale with sample size, bacterial entropy estimates were rarefied by randomly sampling 5,000 subsets of bacterial sequences, each subset matching the size of the corresponding phage dataset for this position. The resulting entropy estimates were averaged. Following Stevens et al. (Stevens et al. 2020), the Shannon diversity ratio was calculated as the ratio of phage entropy to rarefied bacterial entropy (H_phage_/H_bacteria, rarefied_), with values greater than 1 indicating higher amino acid diversity among phage sequences. To visualise the spatial distribution of sequence diversity, structural models of each reference protein were generated using AlphaFold 3, and per-residue Shannon diversity ratios were mapped onto the predicted structures using UCSF ChimeraX.

For each dataset, insertion frequencies were determined by counting the number of sequences containing amino acid residues in alignment columns corresponding to gaps in the reference sequence. Residue occupancy was calculated separately for the phage and bacterial datasets at each reference position and defined as the proportion of sequences containing an amino acid residue rather than a gap. Positions with a phage residue occupancy below 10% were classified as absent from phage sequences. Finally, schematic representations of the reference proteins were generated to indicate functional domain boundaries and residues known to be functionally important, based on annotations retrieved from InterPro, Pfam and UniProt.

## Protein structure and comparison

All protein structures were built using AlphaFold3 and compared using ChimeraX.

## CODE & DATA AVAILABILITY

Code and supporting datasets can be found at https://github.com/Popomis/Nucleoid-associated-proteins-in-bacteriophages.git.

## ACKNOWLEDGEMENTS

We thank Antoine Hocher, Romain Strock, Mart Krupovic, Eugen Pfeifer, and members of the Warnecke lab for advice and discussions. Work in the Warnecke lab was supported by core funding from the UKRI Medical Research Council (MC-A658-5TY40) and the Department of Biochemistry, University of Oxford.

## SUPPLEMENTARY TABLES

**Table S1. Database compilation.** Summary of the public databases used in this study. The reported genome counts were obtained after (i) concatenation of contigs known to belong to the same genome and (ii) dereplication (applied to TemPhD only).

**Table S2. Metadata.** Summary of the metadata associated with genomes from the phage and prokaryotic databases, including information on nucleoid-associated proteins (NAPs) identified using hmmsearch. A detailed description of the file contents is provided in the first worksheet (‘Read_me’).

**Table S3. Removal of contaminants in phage databases.** Summary of the filtering steps performed to remove contaminants from the bacteriophage databases, including putative bacterial genomes (genomes > 1 Mb), eukaryotic and archaeal viruses (identified using the Virus–Host DB, based on their original names, or through host prediction using iPHoP), plasmids and chromosomal elements (identified using geNomad), and genomes with no predicted proteins. This procedure also enabled the identification of additional contigs belonging to the same genome that required concatenation, as well as the identification of phage-plasmids using typing (see Methods). Following these processing steps, 162,864 of the initial 168,921 genomes were retained. *: after dereplication using MMseqs2.

**Table S4. Overview of nucleoid-associated proteins considered in this study.** Summary of the nucleoid-associated proteins (NAPs) investigated in this study, the parameters used for their identification using HMMsearch, and the number of genomes encoding at least one of these proteins in the bacterial, archaeal and bacteriophage databases. Counts for bacterial and archaeal genomes include NAPs encoded by predicted prophages and proviruses, respectively (according to geNomad analysis).

## CONFLICT OF INTEREST

The authors declare that no conflict of interest exists.

## Notes

### Competing Interest Statement

The authors have declared no competing interest.

