## Supplementary Material for "Nucleoid-associated proteins in bacteriophages"

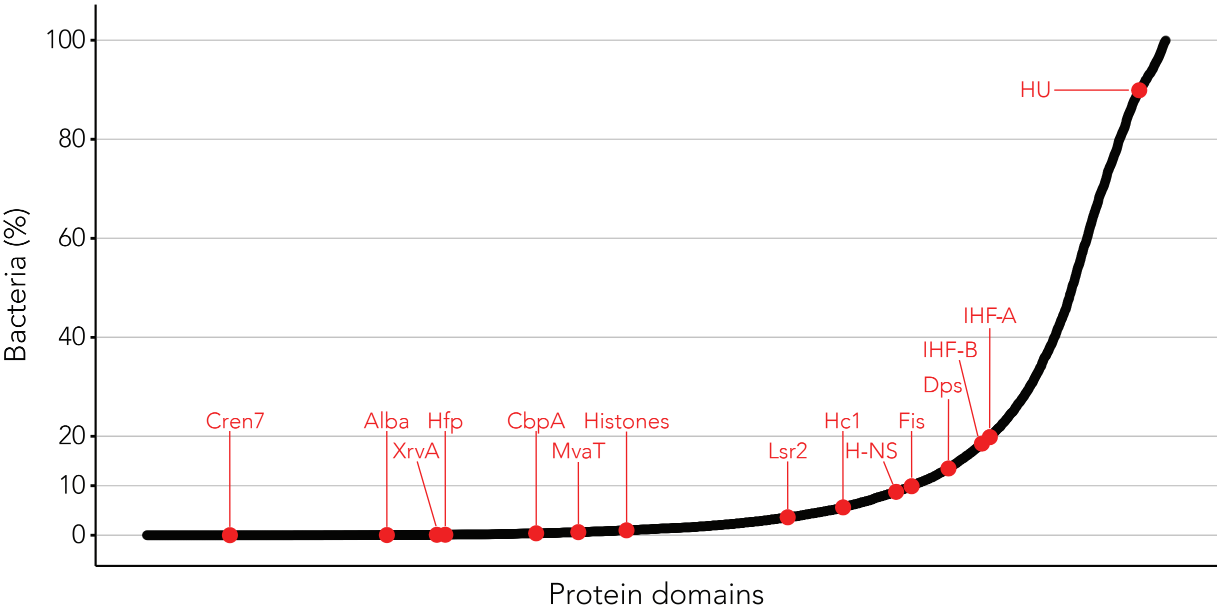


**Figure S1. Nucleoid-associated proteins in bacterial genomes.** Abundance of all HMM models from the Pfam-A database ranked according to their abundance in the bacterial database. NAP domains are highlighted in red.

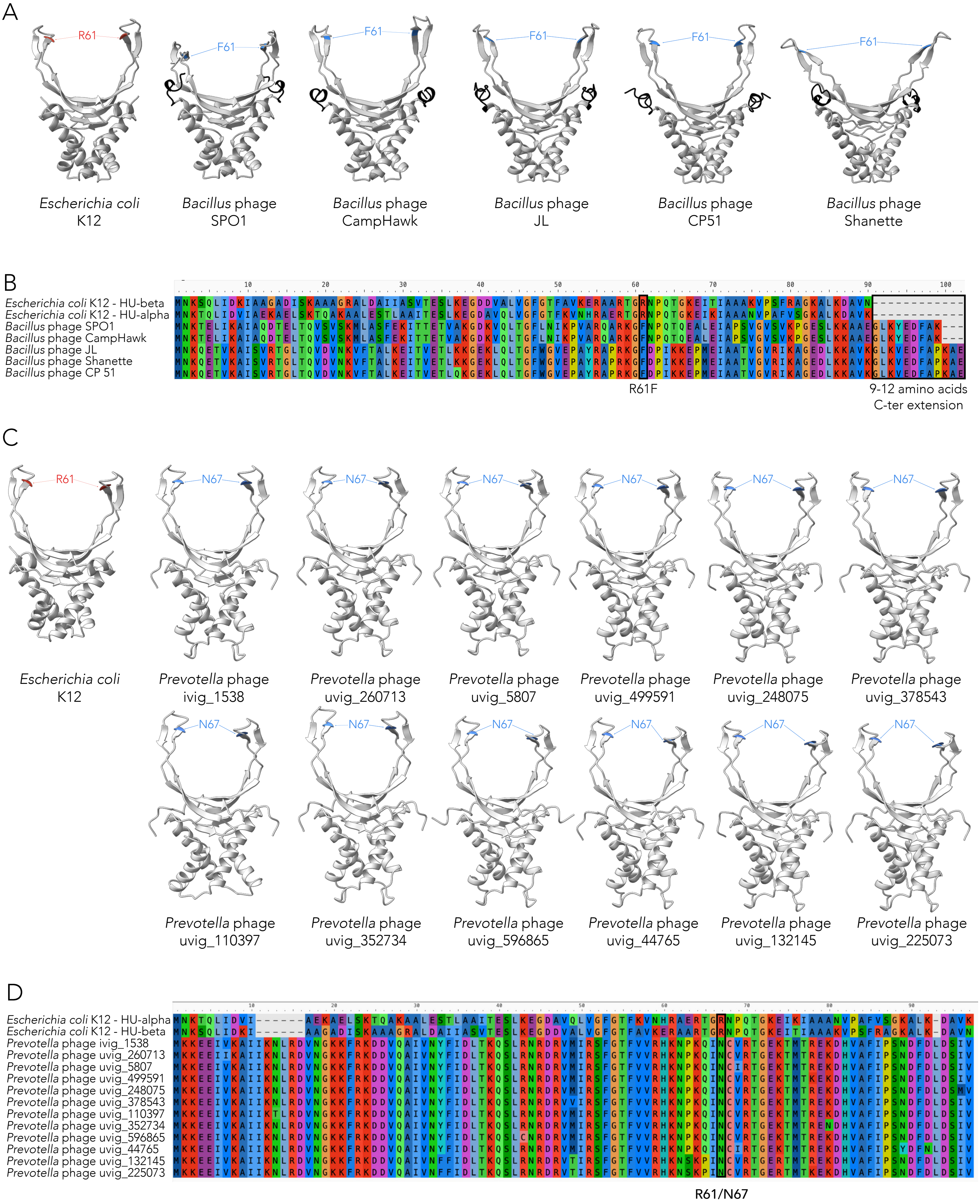



**Figure S2. Phage HU homologs with substitutions at residue R61. A.** Structural view of HU and TF1 homologs predicted using AlphaFold 3. The residue at position 61 is highlighted in red for arginine and in blue for phenylalanine. C-terminal extensions of bacteriophage proteins are shown in black. **B.** Multiple sequence alignment of the corresponding proteins generated using mafft-linsi. Residues at position 61 and C-terminal extensions are outlined in black. **C.** Structural view of *E. coli* HU dimers and homologs encoded by *Prevotella* phages, as predicted using AlphaFold 3. The residue at position 61 (or the equivalent position based on the sequence alignment) is highlighted in red for arginine, and in blue for asparagine. **D.** Multiple sequence alignment of the proteins shown in panel C, generated using mafft-linsi. Residues at position 61 or at 67 (the equivalent position in *Prevotella*) are outlined in black.

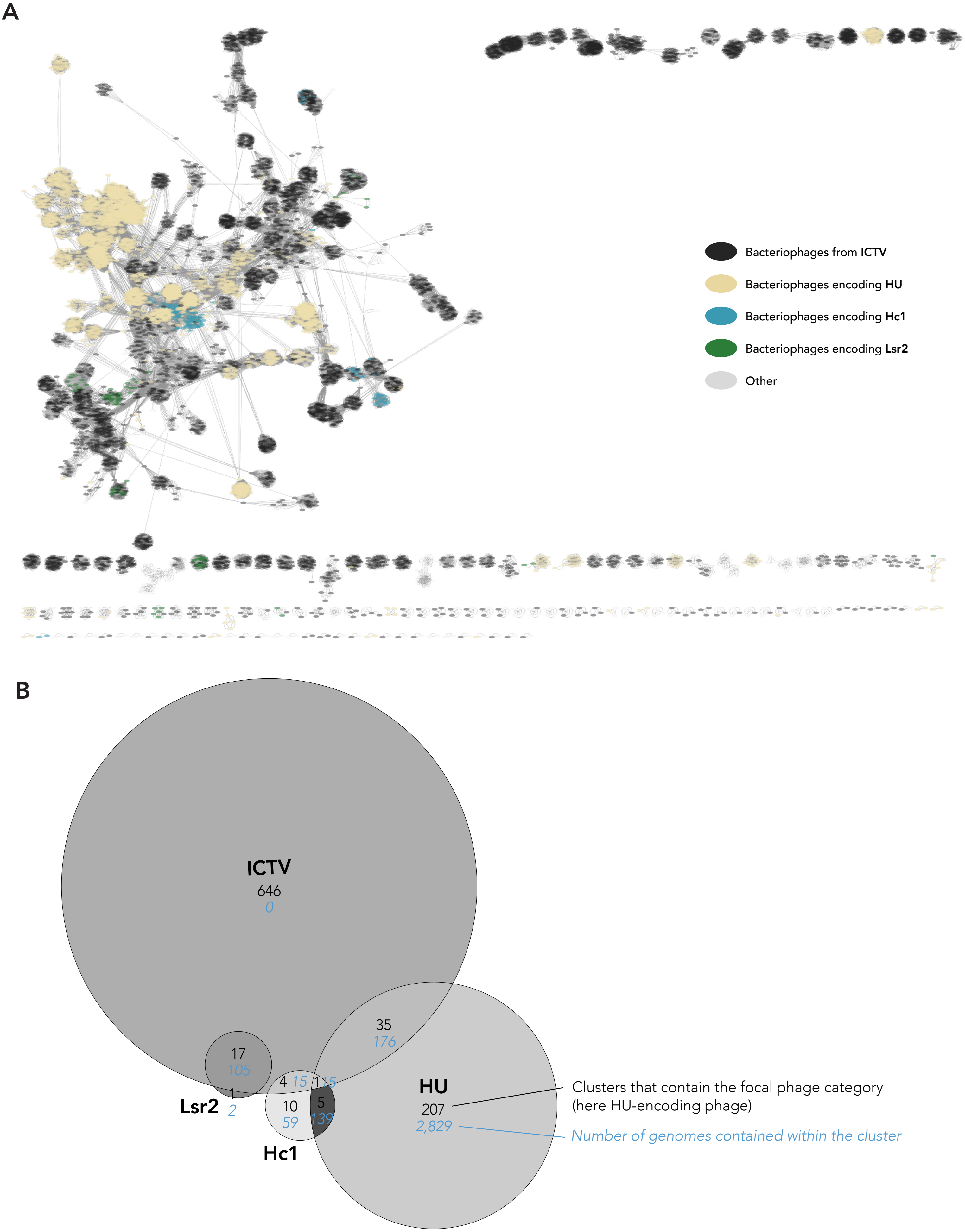


**Figure S3. Network representation of bacteriophage encoding NAPs taxonomy. A.** Network representation of the taxonomy of phages in the database, including those encoding HU (yellow nodes), Hc1 (blue nodes) and Lsr2 (green nodes), and phages from the ICTV database (black nodes). Each node represents a genome, and grey edges represent relationships based on the number of shared protein clusters.
**B.** Venn diagram showing the overlap between clusters containing phages encoding at least one of the main NAPs investigated in this study and bacteriophages from the ICTV database. The numbers of clusters and genomes are indicated in black and blue, respectively.

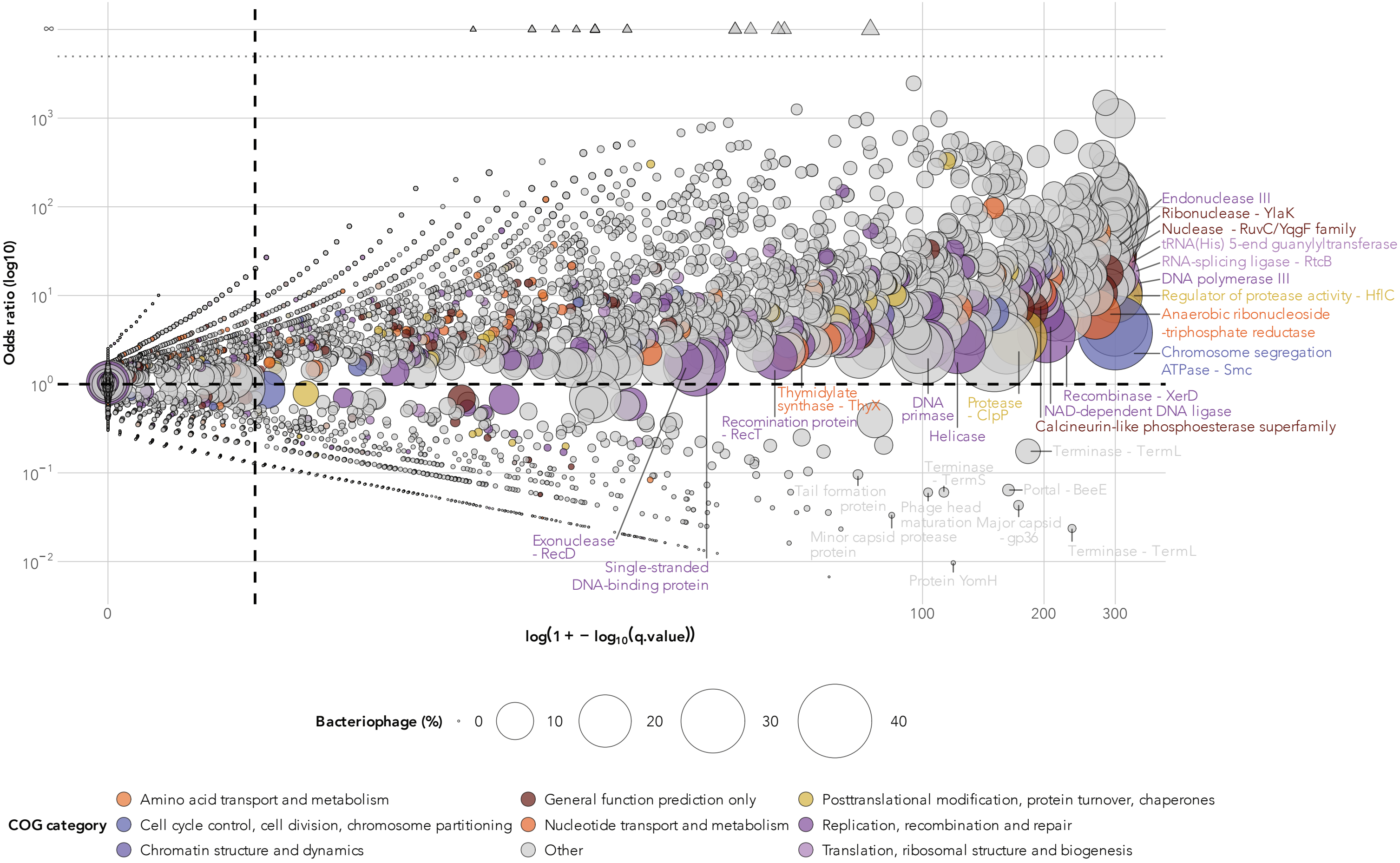


**Figure S4. Co-occurrence of eggNOG features with HU in bacteriophage genomes.** Each bubble represents a distinct eggNOG feature and is positioned according to the strength (odds ratio, y-axis) and statistical significance (Fisher test, x-axis) of its association with HU in bacteriophage genomes, using non-HU-encoding bacteriophages as the reference group. Bubble size is proportional to the percentage of HU-encoding bacteriophages carrying at least one gene assigned to the corresponding eggNOG feature. Features with an infinite odds ratio (i.e. features present in all bacteriophages encoding HU, or absent from all genomes in the reference group, resulting in an infinite odds ratio) are represented by triangles at the top of the plot. As for bubbles, triangle size is proportional to the percentage of bacteriophages encoding HU and carrying the corresponding feature. Features belonging to the main COG categories are colour-coded according to their category, while all other features are shown in grey.

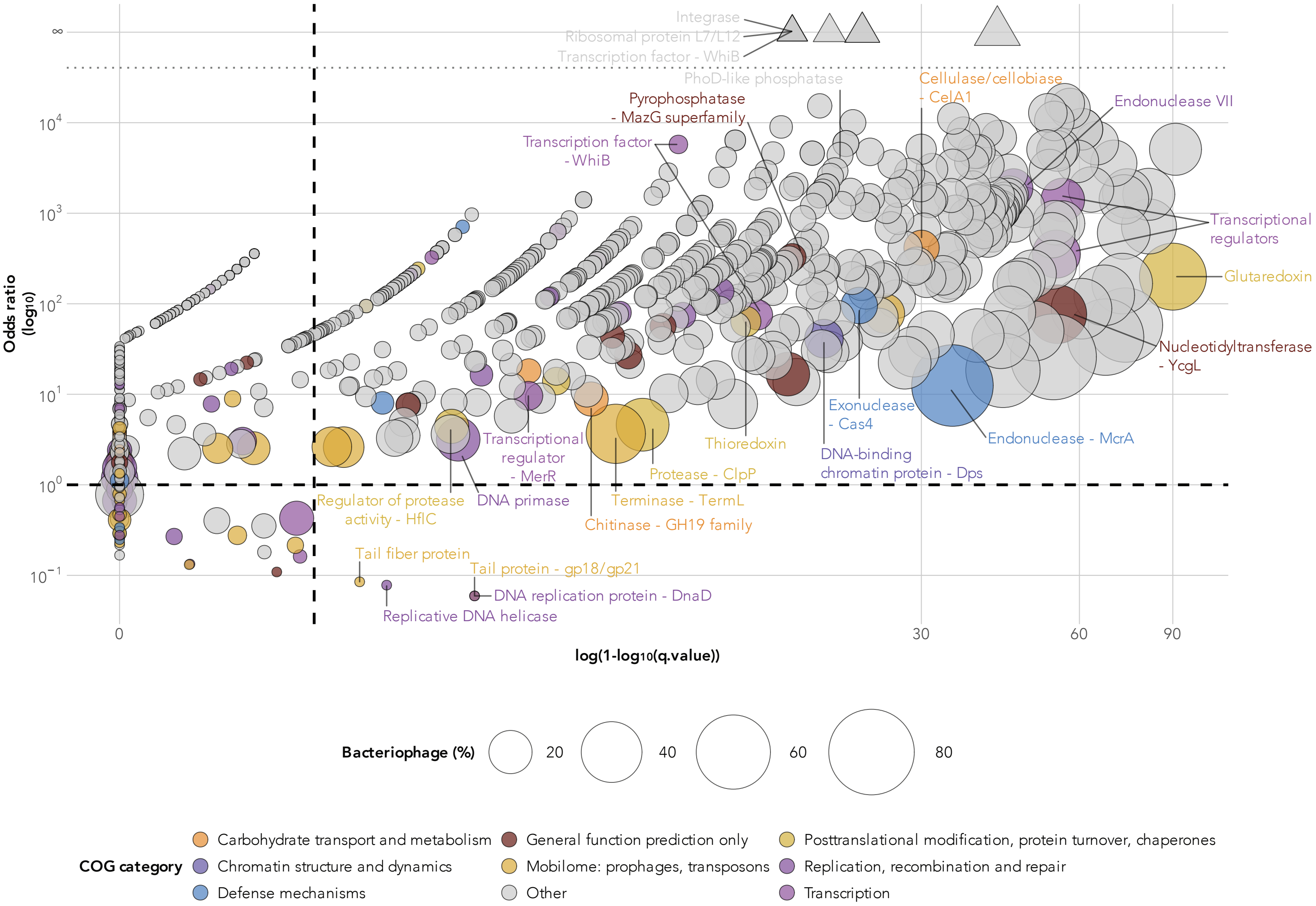



**Figure S5. Co-occurrence of eggNOG features with Lsr2 in bacteriophage genomes.** Analysis and graphic are as described in Figure S4, with Lsr2 replacing HU.

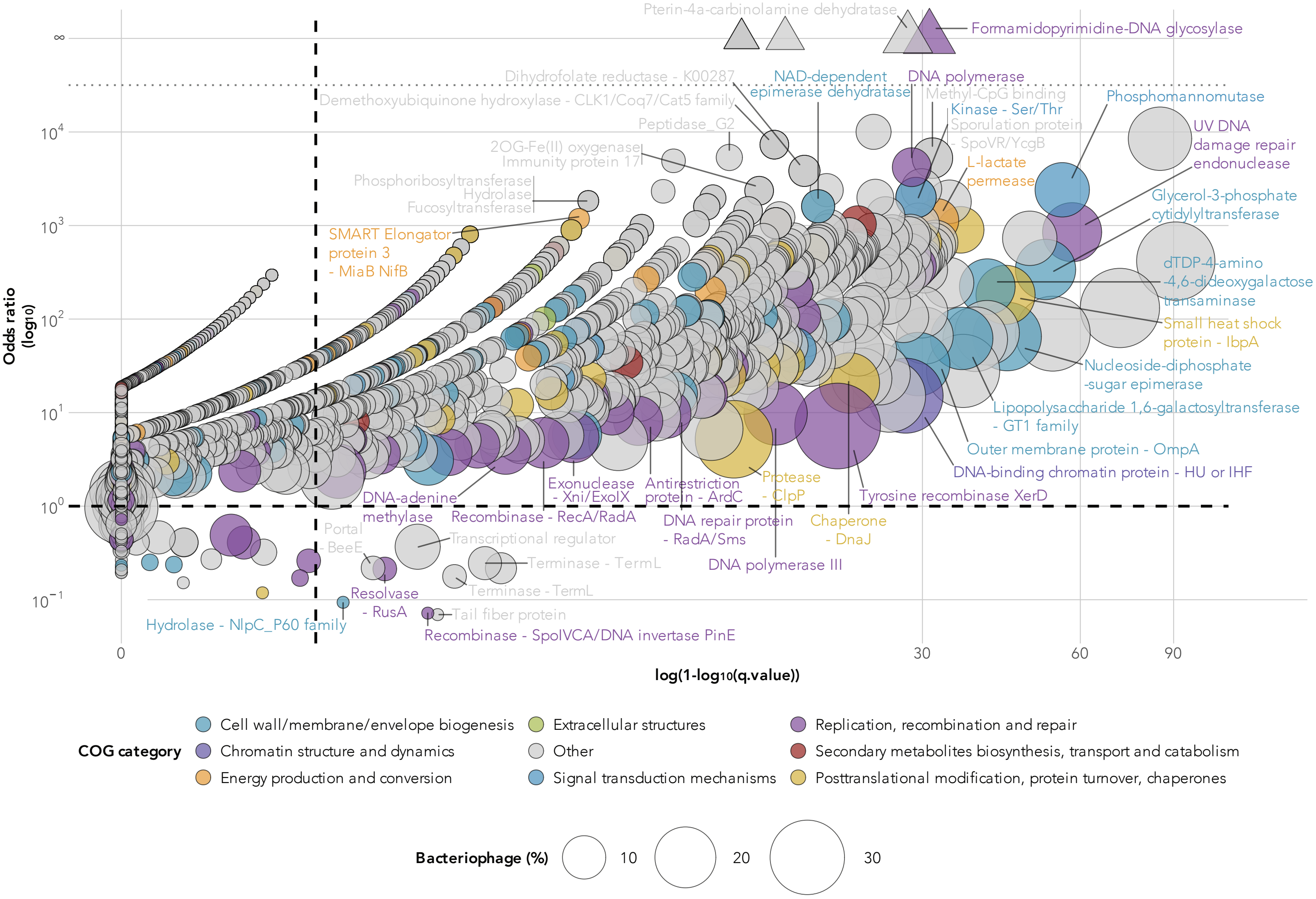


**Figure S6. Co-occurrence of eggNOG features with Hc1 in bacteriophage genomes.** Analysis and graphic are as described in Figure S4, with Hc1 replacing HU.

| **Type of genome** | **Database** | **Number of genomes** | | **Reference** |
| --- | --- | --- | --- | --- |
| | | **Initial set** | **After filtering** | |
| Bacteriophages | ICTV (MSL39_v1) | 5,804 | 5,074 | Simmonds et al. 2024 |
| | RefSeq (release 94) | 2,658 | 46 | Goldfarb et al. 2024 |
| | Gut Phage Database | 142,809 | 141,075 | Camarillo-Guerrero et al. 2021 |
| | TemPhD | 192,326 | 16,588 | Zhang et al. 2022 |
| | Jumbo phages | 85 | 81 | Weinheimer and Aylward 2022 |
| Prokaryotes | Phylogenetically balanced slice of GTDB | 50,700 bacteria<br>3,706 archaea | 50,639 bacteria<br>3,706 archaea | Strock et al. 2025 |

**Table S1. Database compilation**

**Table S2. Removal of contaminants in phage databases**

| **Database** | **Before cleaning** | | | | | | | | **After cleaning** |
|---|---|---|---|---|---|---|---|---|---|
| | Number of genomes | Bacterial contaminants | Eukaryotic / Archaeal viruses | Plasmids and chromosome elements | Phage plasmids | Genomes with no predicted proteins | Genomes predicted to infect Archaea only | Contigs belonging to the same genomes | Number of genomes |
| Jumbo phages | 85 | 0 | 0 | 0 | 0 | 0 | 4 | 0 | 81 |
| Gut Phage DB | 142,809 | 0 | 0 | 1,522 | 239 | 0 | 212 | 0 | 141,075 |
| TemPhD* | 19,355 | 0 | 0 | 2,766 | 783 | 0 | 4 | 0 | 16,588 |
| RefSeq (release 94) | 868 | 0 | 822 | 0 | 0 | 8 | 0 | 0 | 46 |
| ICTV (MSL39_v1) | 5,804 | 7 | 0 | 1 | 4 | 0 | 2 | 27 | 5,074 |
| Total | 168,921 | | | | | | | | 162,864 |

| NAP | Representative protein | | | | HMMsearch | | Filtering | Genomes encoding NAP | | | | |
|---|---|---|---|---|---|---|---|---|---|---|---|---|
| | **Organism** | **Uniprot accession** | **Length (amino acids)** | **Isoelectric point (pI)** | **HMM model** | **Score threshold** | **Size cut-offs (amino acids)** | **Bacterial DB** | | **Archaeal DB** | | **Bacteriophages** |
| | | | | | | | | **Bacterial genome** | **Prophage** | **Archaeal genome** | **Provirus** | |
| **Alba** | *Sulfolobus acidocaldarius* | Q4J973 | 97 | 10.4 | PF01918.24 | --cut_ga | [50 ; 200] | 17 | 0 | 2,549 | 1 | 0 |
| **Histones**<br>HMfA/B<br>Histone<br>Bd0055 | *Methanothermus fervidus*<br>*Homo sapiens*<br>*Bdellovibrio bacteriovorus* | P48781/P19267<br>P84243/P62805<br>Q6MRM1 | 69<br>136/103<br>64 | 9.59 / 8.06<br>11.27 / 11.36<br>8.85 | PF00808.27<br>PF00125.27<br>PF09123.14 | --cut_ga<br>--cut_ga<br>--cut_ga | [40 ; 210]<br>[30 ; 250]<br>[20 ; 200] | 493 | 9 | 2,503 | 1 | 0 |
| **CbpA** | *Escherichia coli* | P36659 | 306 | 6.3 | New | -T 464 | [250 ; 400] | 192 | 2 | 0 | 0 | 7 |
| **Cren7** | *Sulfolobus acidocaldarius* | Q4J985 | 59 | 9.99 | PF11520.11 | --cut_ga | [10 ; 110] | 2 | 0 | 214 | 0 | 0 |
| **Dps** | *Escherichia coli* | P0ABT2 | 167 | 5.7 | New | -T 130 | [100 ; 230] | 6,780 | 57 | 412 | 0 | 8 |
| **Fis** | *Escherichia coli* | P0A6R3 | 98 | 9.3 | New | -T 75 | [50 ; 150] | 4,979 | 34 | 1 | 0 | 13 |
| **H-NS** | *Escherichia coli* | P0ACF8 | 137 | 5.4 | PF00816.24 | --cut_ga | [60 ; 200] | 4,399 | 104 | 1 | 0 | 21 |
| **Hc1** | *Chlamydia trachomatis* | B0B8W9 | 125 | 10.6 | PF07432.17 | --cut_ga | [30 ; 250] | 2,813 | 49 | 105 | 7 | 138 |
| **Hfp** | *Escherichia coli* | A0A454A4Z3 | 134 | 5.2 | New | -T 195 | [70 ; 200] | 49 | 3 | 0 | 0 | 2 |
| **HU** | *Escherichia coli* | P0ACF0 | 90 | 9.5 | PF00216.24 | --cut_ga | [40 ; 200] | 45,374 | 954 | 181 | 6 | 3,938 |
| **IHF-A** | *Escherichia coli* | P0A6X7 | 99 | 9.3 | New | -T 130 | [50 ; 160] | 9,965 | 73 | 1 | 0 | 5 |
| **IHF-B** | *Escherichia coli* | P0A6Y1 | 94 | 9.3 | New | -T 128 | [50 ; 160] | 9,311 | 65 | 0 | 0 | 0 |
| **Lsr2** | *Mycobacterium tuberculosis* | P9WIP7 | 112 | 10.0 | PF11774.11 | --cut_ga | [50 ; 200] | 1,829 | 46 | 0 | 0 | 113 |
| **MvaT** | *Pseudomonas aeruginosa* | Q9HW86 | 124 | 9.4 | New | -T 29 | [60 ; 210] | 312 | 4 | 0 | 0 | 0 |
| **XrvA** | *Xanthomonas oryzae* | Q56835 | 133 | 9.4 | New | -T 69 | [60 ; 220] | 43 | 0 | 0 | 0 | 0 |

**Table S4. Overview of nucleoid-associated proteins considered in this study**
